# GGPP availability constrains the duration of STING signaling

**DOI:** 10.64898/2026.12.07.771765

**Authors:** Kang Fu, Yuning Cao, Hongying Xiao, Jing Han, Xiaoying Zhou, Ningning Cai, Jing Xue, Xiaoning Li, Xianqiang Ma, Yang Yang, Yan Shi, Qiancheng Zhao, Xiaorui Chen, Eric Oldfield, Xiaoying Zhang, Rong Mu, Conggang Zhang, Yonghui Zhang

## Abstract

The duration of innate immune signaling depends on cellular processes that attenuate activated signals. Here, we identify geranylgeranyl diphosphate (GGPP), a nonsterol product of the mevalonate pathway, as metabolic support for STING attenuation. Statins and nitrogen-containing bisphosphonates inhibit distinct steps of this pathway. We found that both drug classes suppressed established tumors through host STING, type I interferon signaling and CD8⁺ T cells. Mechanistically, pathway inhibition preserved STING arrival at the Golgi but delayed its subsequent endolysosomal attenuation, prolonging TBK1–IRF3 signaling. Genetic perturbation of GGPP synthesis and rescue with geranylgeraniol, a precursor that replenishes intracellular GGPP, implicated GGPP availability. Pharmacological inhibition of GGTase-II reproduced delayed STING attenuation and enhanced responses to TLR3 and TLR9 agonists, implicating Rab prenylation. Pathway inhibition also improved antiviral and combination-treatment outcomes, whereas geranylgeraniol suppressed ongoing interferon transcription in Trex1-deficient macrophages and patient-derived immune cells. These findings show that metabolic supply supports the timely attenuation of activated STING, linking GGPP availability to the persistence and functional consequences of innate immune signaling.

## INTRODUCTION

Innate immune responses must be limited in duration to protect the host without sustaining tissue-damaging inflammation. Receptor engagement initiates these responses, but their persistence also depends on the cellular processes that attenuate activated signals. How metabolite availability supports this capacity remains incompletely understood. Nucleic-acid sensing provides a setting in which to examine this question: it supports antiviral defense and antitumor immunity, while persistent signaling can drive inflammatory disease. Cytosolic DNA activates cyclic GMP–AMP synthase (cGAS) to produce cGAMP, which binds stimulator of interferon genes (STING) and drives its exit from the endoplasmic reticulum (ER). After trafficking to the Golgi, STING signals through TBK1 and IRF3 to induce type I interferons (IFN-I). Activated STING is subsequently transported through post-Golgi compartments to acidified endolysosomes, where its attenuation and degradation limit the duration of the response^1–5^. Endosomal maturation and lysosomal sorting likewise regulate signaling initiated by TLR3 and TLR9^6,7^. The duration of nucleic-acid-induced immunity therefore depends not only on the initiating stimulus but also on how efficiently activated signaling components are attenuated and removed.

Statins and nitrogen-containing bisphosphonates provide an unexpected context in which to examine this control. These widely prescribed drugs inhibit distinct enzymes of the mevalonate pathway—HMG-CoA reductase and farnesyl diphosphate synthase, respectively—yet both have been associated with favorable outcomes in some viral infections and cancers, settings in which IFN-I can contribute to host defense^8,9^. Biochemically, both classes reduce the availability of sterol and geranylgeranyl diphosphate (GGPP). GGPP is the lipid donor for two prenyltransferases with distinct substrates and cellular functions: GGTase-I geranylgeranylates signaling GTPases such as Rac1 and RhoA, whereas GGTase-II prenylates the Rab proteins that organize endolysosomal traffic^10,11^. Connections between mevalonate metabolism and IFN-I immunity have already emerged. Restricting cholesterol biosynthetic flux can induce STING-dependent IFN-I signaling^12^, and cholesterol homeostasis influences STING trafficking through ER retention and NPC1-dependent lysosomal delivery^13,14^. GGTase-I-dependent modification of Rac1 restrains RIG-I–MAVS responses^15^. These observations leave open several biochemically distinct routes through which mevalonate-pathway inhibition could alter IFN-I responses, including sterol homeostasis, signaling-protein prenylation and Rab-dependent membrane traffic.

Here we report that mevalonate pathway inhibition by statins or bisphosphonates restricts established tumor growth through host STING and IFN-I signaling, promoting CD8⁺ T-cell-dependent tumor control. STING was required for the antitumor activity conferred by drug-treated dendritic cells. Mechanistically, both drug classes permitted STING redistribution to the Golgi but delayed its subsequent endolysosomal attenuation, extending TBK1–IRF3 activation and interferon output. Myeloid deletion of GGPP synthase enhanced agonist-induced interferon transcription, whereas geranylgeraniol (GGOH) supplementation restored STING association with acidic compartments and reduced the enhanced interferon output. Pharmacological inhibition of GGTase-II implicated GGPP-dependent Rab prenylation in STING attenuation while also augmenting TLR3 and TLR9 responses. Limiting pathway activity strengthened antiviral and antitumor immunity, whereas increasing GGPP availability restrained ongoing interferon transcription. These findings identify GGPP availability as a metabolic determinant of STING signal duration and of the protective or pathological consequences of IFN-I immunity.

## RESULTS

### Mevalonate-pathway inhibition controls established tumors through a STING-dependent innate-to-adaptive immune response

To determine whether inhibition at distinct steps of the mevalonate pathway produced a shared antitumor response, we used simvastatin and zoledronate as representatives of the statin and nitrogen-containing bisphosphonate classes, respectively. Hereafter, we refer to intervention with either drug as mevalonate-pathway inhibition (MVAi). In BALB/c mice bearing established 4T1 mammary carcinomas, initiating treatment once tumors reached 50–100 mm^3^ suppressed subsequent tumor expansion for both compounds **(Figure 1A)**. This antitumor activity extended to CT26 colon carcinoma, A20 B-cell lymphoma, and B16F10 melanoma models **(Figure S1A)**. In a pulmonary metastasis model using luciferase-expressing 4T1 cells, treatment starting seven days post-inoculation markedly reduced metastatic burden, confirmed by bioluminescence imaging and lung nodule counts **(Figures S1B and S1C)**.

**Figure 1.**
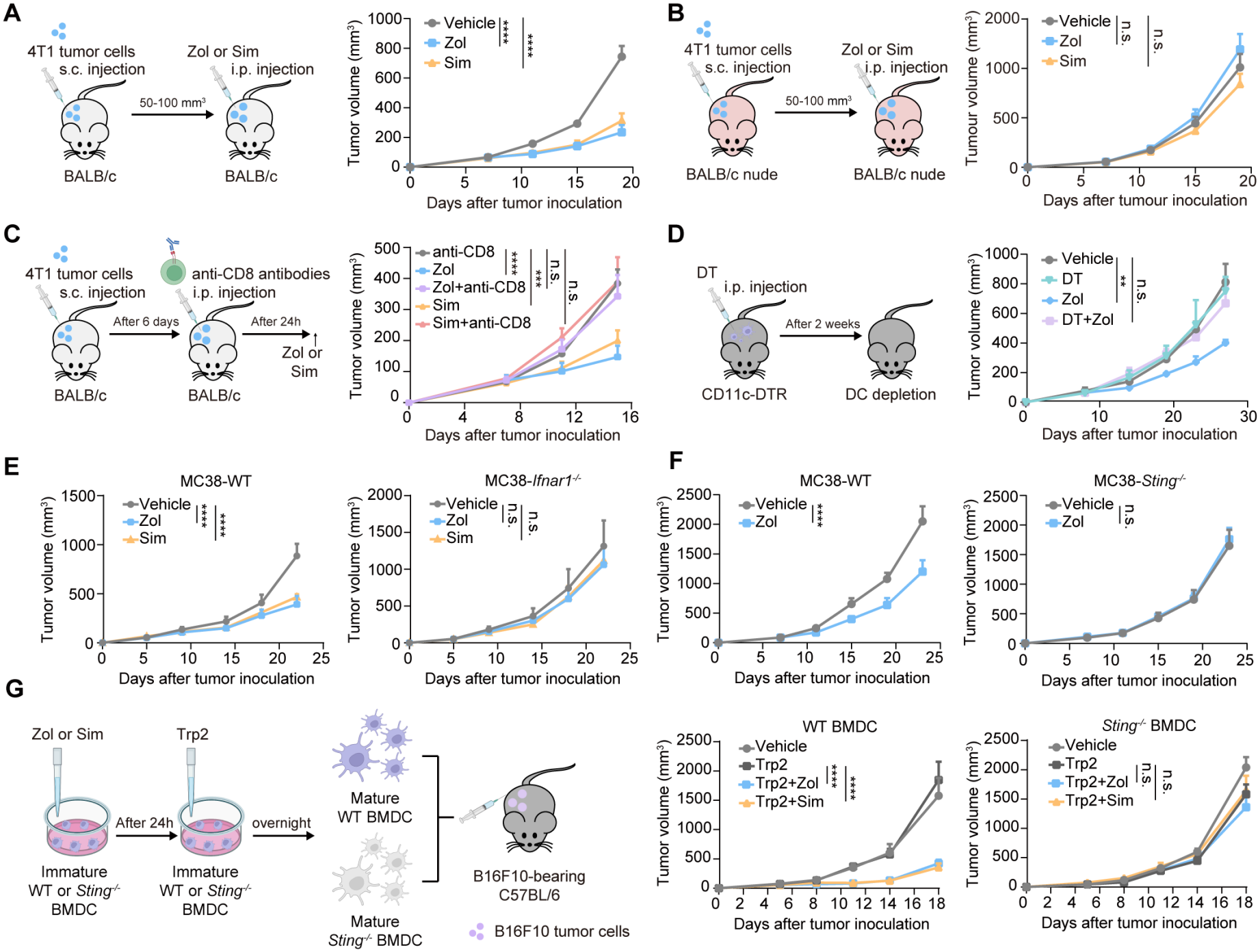
Tumor control by mevalonate-pathway inhibition requires host STING and IFN-I signaling. **(A)** Experimental schema (left) and tumor growth curves (right) in immunocompetent BALB/c mice bearing 4T1 tumors and treated with Zol (2 mg/kg, every 4 days) or Sim (2 mg/kg, every 2 days) after tumors reached 50–100 mm^3^ (n = 5 mice per group). **(B)** Experimental schema (left) and tumor growth curves (right) for BALB/c nude mice (n = 7 mice per group) bearing 4T1 tumors and treated with the same MVAi regimens as in **(A)**. **(C)** Effect of CD8⁺ T cells (n = 5 mice per group) in the MVAi-mediated tumor control in the 4T1 model. CD8^+^ T cells were depleted using neutralizing antibodies (100 μg/mouse). Experimental schema (left) and tumor growth curves (right) are shown. **(D)** Effect of diphtheria toxin (DT)-mediated dendritic cell (DC) depletion on Zol-mediated tumor control in the MC38 model using CD11c-DTR mice treated with DT (2 μg/kg) (n = 5−7 mice per group). Experimental schema (left) and tumor growth curves (right) are shown. **(E)** Tumor growth curves in WT and *Ifnar1*^⁻/⁻^ C57BL/6 mice bearing MC38 tumors and treated with Zol (2 mg/kg, every 4 days) or Sim (2 mg/kg, every 2 days) after tumors reached 50–100 mm^3^ (WT, n = 6−8 mice per group; *Ifnar1*^⁻/⁻^, n = 7 mice per group). **(F)** Tumor growth curves in WT and *Sting*^⁻/⁻^ C57BL/6 mice bearing MC38 tumors and treated with Zol (2 mg/kg, every 4 days) after tumors reached 50–100 mm^3^ (WT, n = 5−7 mice per group; *Sting*^⁻/⁻^, n = 10−11 mice per group). **(G)** Antitumor effects of WT or *Sting*^⁻/⁻^ BMDCs pretreated with MVAi in a subcutaneous B16F10 melanoma model. BMDCs were treated with MVAi (3 μM Zol or 1 μM Sim) for 24h, pulsed overnight with Trp2 peptide (specific antigen for B16F10, 50 μg/ml), and injected (1 × 10^6^ cells per mouse) via hind footpads after tumor inoculation (n = 6−8 mice per group). Data are mean ± SEM. *p* values were determined with two-way analysis of variance (ANOVA) [(A) to (G)]. ns, not significant; \**p* < 0.05; \*\**p* < 0.01; \*\*\**p* < 0.001; \*\*\*\**p* < 0.0001.

We next evaluated whether host adaptive immunity was necessary for tumor control. Neither agent controlled 4T1 tumors in athymic nude mice, and this loss of efficacy was observed across all other subcutaneous models and the pulmonary metastasis model **(Figures 1B and S1B–S1D)**. Depleting CD8⁺ T cells completely abolished tumor control, whereas CD4⁺ T-cell depletion had minimal impact **(Figures 1C and S1E)**. Thus, the efficacy of both inhibitors required host CD8⁺ T cells.

We then traced this adaptive response back to its innate drivers. Dendritic cells (DCs) prime tumor-reactive CD8⁺ T cells through mechanisms supported by IFN-I signaling^16,17^. Diphtheria toxin-mediated depletion of CD11c⁺ cells in MC38-bearing CD11c-DTR mice^18^ abrogated zoledronate-induced tumor control **(Figure 1D)**. MVAi similarly failed to restrain MC38 growth in *Ifnar1*-deficient mice, supporting a requirement for host IFN-I signaling in these models, which was also evident in the B16F10 model **(Figures 1E and S1F)**.

To identify which IFN-I-inducing pathway supported tumor control, we evaluated mice lacking STING, MAVS, or TRIF, adaptor proteins that bridge distinct innate pathways to TBK1–IRF3 activation and IFN-I induction^19^. MVAi maintained its efficacy against MC38 tumors in *Mavs*- and *Ticam1*-deficient mice, but completely lost activity in *Sting1*-deficient hosts **(Figures 1F and S1G)**. We next examined the requirement for STING in drug-conditioned BMDCs by adoptively transferring MVAi-conditioned, Trp2-pulsed wild-type bone marrow-derived dendritic cells (BMDCs) into B16F10-bearing mice, which effectively blunted tumor growth; in contrast, identically treated *Sting1*-deficient BMDCs conferred no protection **(Figure 1G)**. Therefore, statins and bisphosphonates require STING and host IFN-I signaling to engage CD8⁺ T-cell-mediated tumor control.

### Mevalonate-pathway inhibition prolongs STING signaling by delaying endolysosomal attenuation

Because STING was required for tumor control conferred by MVAi-treated BMDCs, we examined how pathway inhibition altered the STING response. Upon activation, STING translocates from the endoplasmic reticulum (ER) to the Golgi to initiate TBK1–IRF3 signaling, after which it is routed to acidified endolysosomes for degradation^1–5^. We tracked STING localization, protein abundance, and downstream signaling over time. In HeLa cells expressing hSTING-110–GFP, both simvastatin and zoledronate preserved cGAMP-induced Golgi localization at 2 h, as indicated by colocalization with GM130 **(Figure 2A)**. However, kinetic analysis revealed prolonged STING retention: while signal intensity was comparable across groups at 60 min, fluorescence remained elevated in drug-treated cells at 120 and 240 min, times at which control signals had waned **(Figure 2B)**. This retention was accompanied by sustained downstream signaling, with higher phosphorylated TBK1 levels at 120 min that persisted through 240 min under zoledronate treatment **(Figure 2B)**.

**Figure 2.**
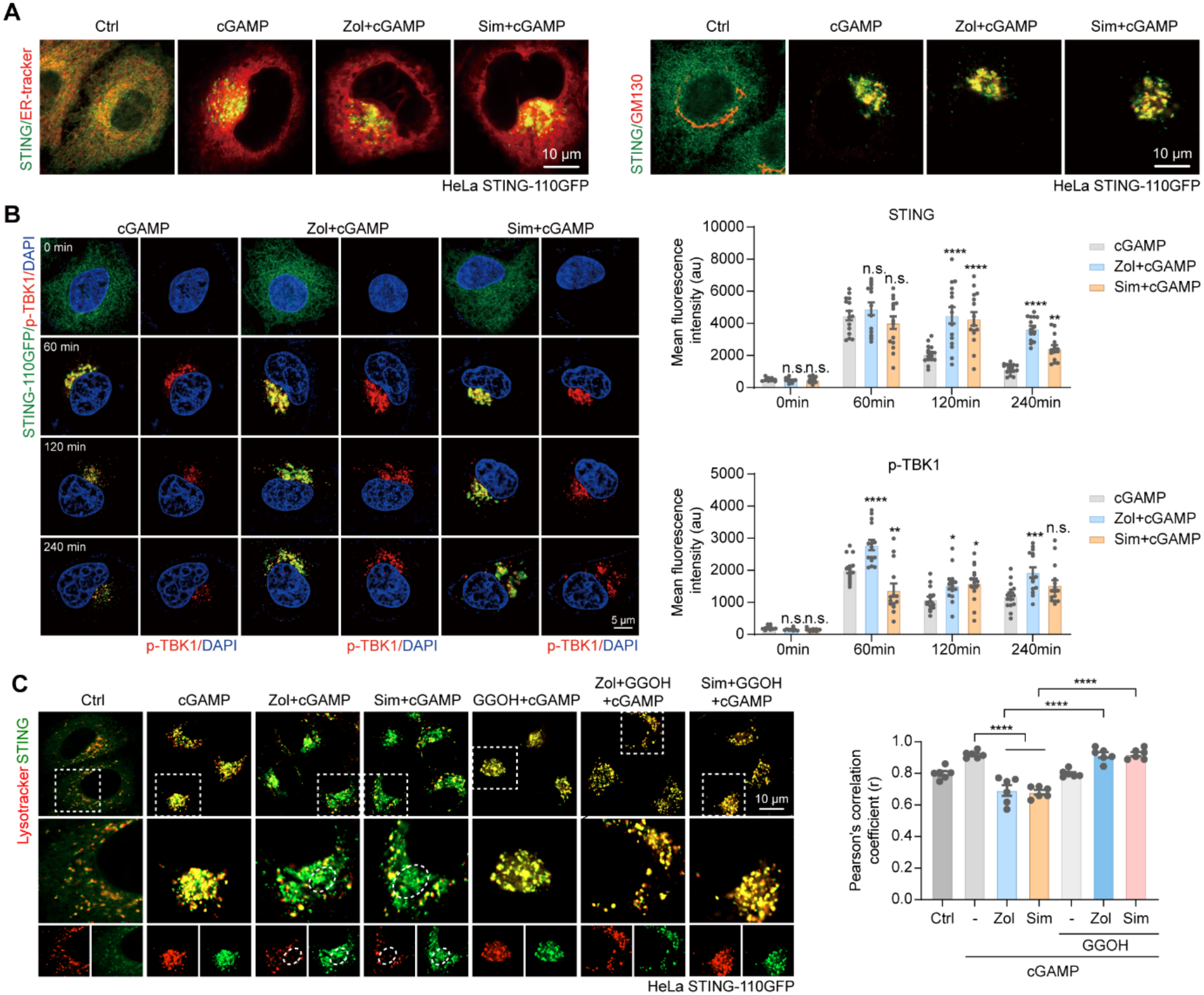
Mevalonate-pathway inhibition prolongs STING signaling by delaying endolysosomal attenuation. **(A)** Representative confocal images of STING localization relative to the endoplasmic reticulum (ER; ER-tracker) or Golgi (GM130) in HeLa cells stably expressing hSTING-110-GFP. Cells were treated with or without Zol (5 μM) or Sim (2 μM) for 12 h and then stimulated with cGAMP (2 μM) for 2 h. Scale bars, 10 μm. **(B)** Time-resolved confocal imaging of STING and phosphorylated TBK1 (p-TBK1) in HeLa-hSTING-110-GFP cells treated with Zol (5 μM) or Sim (2 μM) for 12 h and then stimulated with cGAMP (8 μM). STING and p-TBK1 mean fluorescence intensities were quantified at the indicated times (n = 9−15 cells per group). Scale bar, 5 μm. **(C)** Colocalization of STING and LysoTracker in HeLa cells stably expressing hSTING-110-GFP pretreated with Zol (5 μM) or Sim (2 μM) for 12 h, then stimulated with cGAMP (8 μM) for 2 h. Where indicated, geranylgeraniol (GGOH, 40 μM) was co-administered with MVAi to restore GGPP availability. Representative images (left) and Pearson’s correlation coefficients (right), quantified using ImageJ, are shown (n = 6 per group). Scale bar, 10 μm (upper images). Data are mean ± SEM. *p* values were determined with one-way ANOVA (C) or two-way analysis of variance (ANOVA) [(B)]. ns, not significant; \**p* < 0.05; \*\**p* < 0.01; \*\*\**p* < 0.001; \*\*\*\**p* < 0.0001.

To clarify the basis of this delayed clearance, we examined STING transport into acidic organelles. At 12 h post-cGAMP stimulation, colocalization between STING and LysoTracker-positive compartments was significantly reduced by both drugs **(Figure 2C)**. This combination of intracellular retention and reduced lysosomal targeting points to delayed endolysosomal attenuation. Primary BMDCs displayed comparable kinetics: following DMXAA stimulation, simvastatin and zoledronate delayed the loss of total STING protein and prolonged the phosphorylation of STING, TBK1, and IRF3 **(Figure 3A)**. Furthermore, both drugs boosted IFN-β secretion in BMDC supernatants collected 24 h after challenge with interferon-stimulatory DNA (ISD) or poly(dA:dT) **(Figure 3B)**. Together, these data indicate that MVAi delays post-Golgi STING clearance, prolonging TBK1–IRF3 signaling and escalating IFN-β output. Because these drugs perturb multiple mevalonate intermediates, we next sought the specific metabolite responsible for this effect.

**Figure 3.**
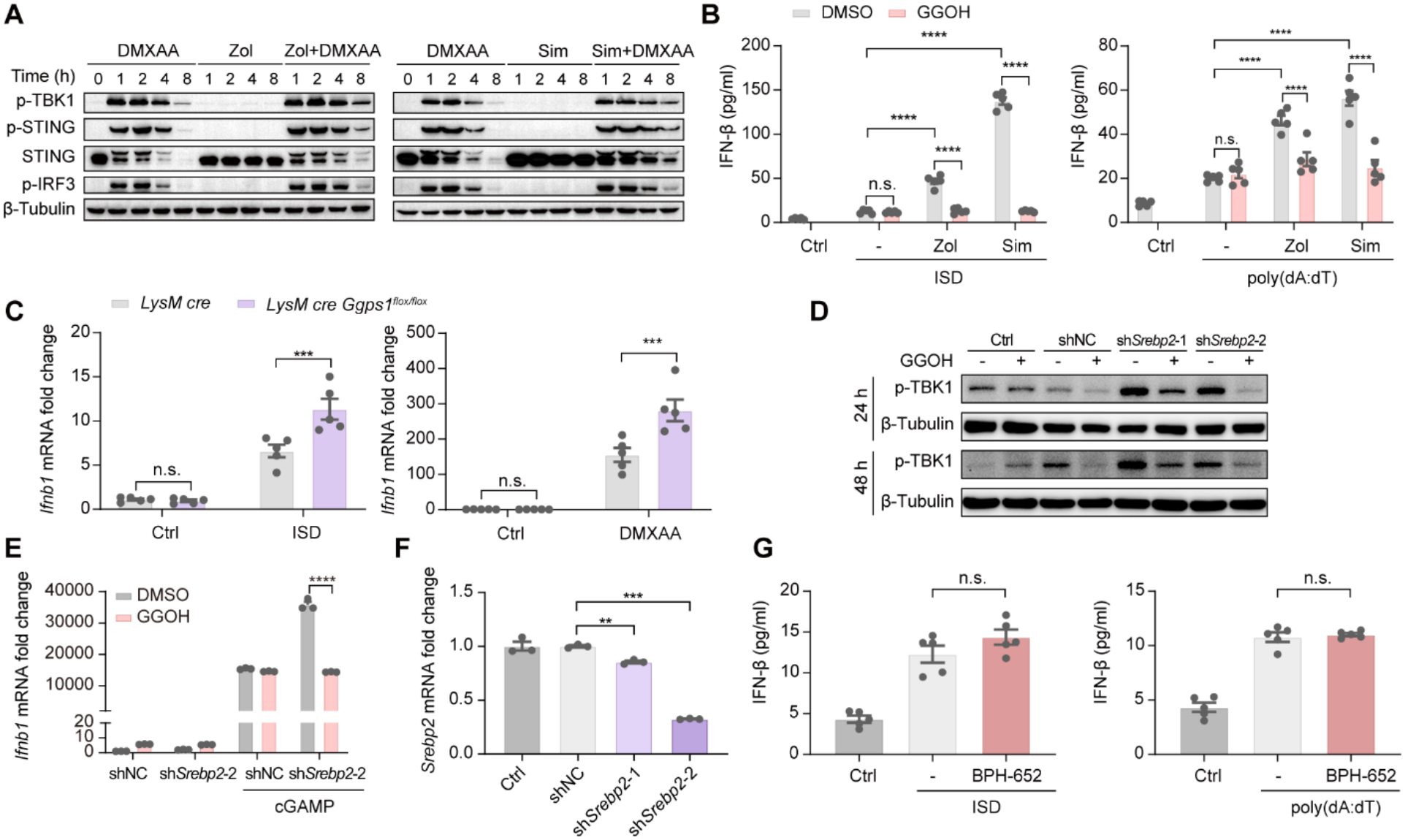
Reduced GGPP availability underlies enhanced STING signaling. **(A)** Immunoblot analysis of STING pathway signaling in BMDCs pretreated with Zol (3 μM) or Sim (1 μM) for 18 h and stimulated with DMXAA (15 μM) for the indicated times. Phosphorylation of TBK1 (p-TBK1), STING (p-STING), and IRF3 (p-IRF3), as well as total STING levels, were assessed. **(B)** IFN-β concentrations in BMDC supernatants after treatment with Zol (5 μM) or Sim (1 μM) for 18 h, followed by ISD or poly(dA:dT) (1 μg/ml) for 24 h, with or without GGOH (20 μM), measured by ELISA (n = 5 per group). (C) *Ifnb1* mRNA in BMDCs from *LysM-Cre Ggps1*^fl/fl^ mice and littermate controls after stimulation with ISD (1 μg/ml for 18 h) or DMXAA (10 μg/ml for 12 h), measured by qPCR (n = 5 per group). **(D)** Immunoblot analysis of p-TBK1 in DC2.4 cells transfected with control shRNA or either of two independent *Srebp2*-targeting shRNAs (*Srebp2*-1 and *Srebp2*-2), with or without GGOH (20 μM). Cells were analyzed 24 or 48 h after treatment. **(E)** *Ifnb1* mRNA in DC2.4 cells transfected with sh*Srebp2*-2 or shNC, treated with or without GGOH (20 μM, 24 h) and stimulated with cGAMP (10 μg/ml, 2 h), measured by qPCR (n = 3 per group). **(F)** *Srebp2* knockdown efficiency in DC2.4 cells transfected with specific shRNAs, measured by qPCR (n = 3 per group). **(G)** IFN-β concentrations in BMDC supernatants after treatment with or without the squalene synthase inhibitor BPH-652 (1 μM) for 18 h, followed by ISD or poly(dA:dT) (1 μg/ml) for 24 h, measured by ELISA (n = 5 per group). Data are mean ± SEM. Data are representative of three [(A) to (C) and (G)] independent experiments. *p* values were determined with one-way ANOVA [(F) and (G)] or two-way analysis of variance (ANOVA) [(B), (C) and (E)]. ns, not significant; \**p* < 0.05; \*\**p* < 0.01; \*\*\**p* < 0.001; \*\*\*\**p* < 0.0001.

### Reduced GGPP availability underlies enhanced STING signaling

The mevalonate pathway diverges at farnesyl diphosphate (FPP) into sterol synthesis and nonsterol routes, including GGPP production^20^. Because statins and bisphosphonates block flux upstream of these branches, we sought to isolate the metabolite responsible. BMDCs from mice with a myeloid-specific *Ggps1* deletion (encoding GGPP synthase) exhibited higher *Ifnb1* expression than control cells following stimulation with ISD or DMXAA **(Figure 3C)**. We then tested whether GGOH supplementation could reverse the enhanced response. Supplementation with geranylgeraniol (GGOH), which can replenish GGPP through intracellular salvage^21^, completely blocked the simvastatin- and zoledronate-induced increases in IFN-β production following ISD or poly(dA:dT) stimulation **(Figure 3B)**. GGOH also normalized STING localization to LysoTracker-positive lysosomes in drug-treated HeLa cells **(Figure 2C)**.

We further disrupted the pathway by knockdown of SREBP2, the primary transcriptional regulator of mevalonate enzyme expression^22^. In DC2.4 cells, two distinct shRNAs targeting SREBP2 increased TBK1 phosphorylation and cGAMP-induced *Ifnb1* transcription, both of which were fully reversed by GGOH **(Figures 3D–3F)**. The phenotype induced by SREBP2 depletion thus mirrors the GGPP-dependent effects of statins and bisphosphonates. Conversely, selectively blocking the sterol pathway using the squalene synthase inhibitor BPH-652^23^ failed to increase IFN-β output after ISD or poly(dA:dT) challenge **(Figure 3G)**. Genetic ablation of GGPP synthesis, chemical rescue by GGOH across three distinct intervention models, and the lack of effect with direct sterol inhibition together identify reduced GGPP availability as a major contributor to enhanced STING responses during MVAi.

### GGTase-II inhibition prolongs STING signaling and enhances endosomal TLR responses

GGPP serves as the lipid donor for both GGTase-I and GGTase-II, which modify distinct protein targets. Deletion of the GGTase-I subunit *Pggt1b* augments RIG-I–MAVS signaling without altering cGAMP or ISD responses^15^. This specificity, coupled with the altered STING trafficking during MVAi, led us to evaluate GGTase-II-dependent prenylation of Rab GTPases, which regulates membrane attachment and endosomal transport. In DMXAA-stimulated BMDCs, the GGTase-II inhibitor 3-PEHPC^24^ delayed total STING clearance and extended STING, TBK1, and IRF3 phosphorylation **(Figure 4A)**. It also boosted DMXAA-induced secretion of IFN-β, TNF-α, and IL-6 in bone marrow-derived macrophages (BMDMs) **(Figure 4B)**. By recapitulating the delayed STING degradation and heightened cytokine release seen with MVAi, GGTase-II inhibition implicates GGPP-dependent Rab prenylation in STING attenuation.

**Figure 4.**
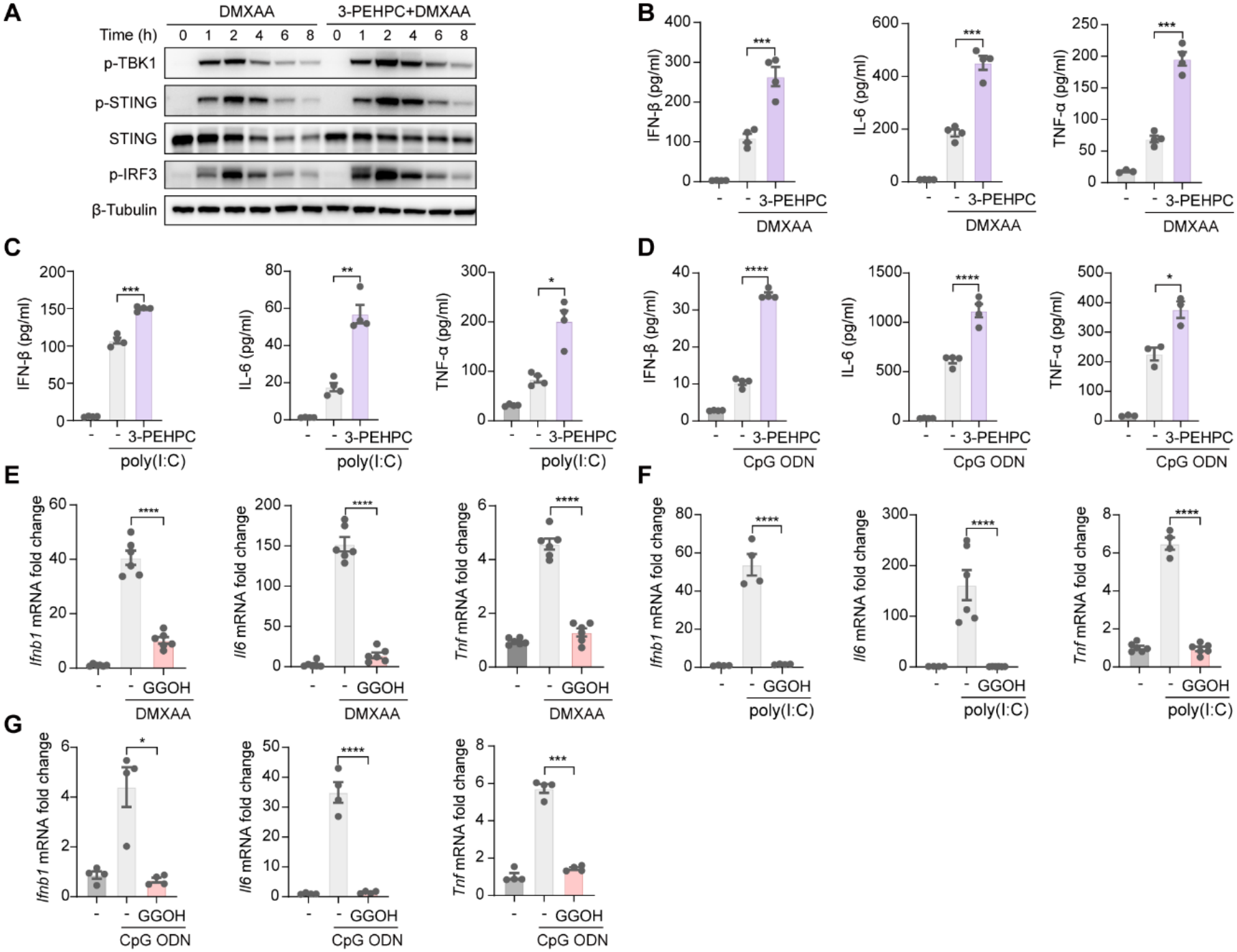
GGTase-II inhibition prolongs STING signaling and enhances endosomal TLR responses. **(A)** Immunoblot analysis of p-IRF3, STING, p-STING, and p-TBK1 in BMDCs pretreated with or without 3-PEHPC (1 mM, 18 h) and stimulated with DMXAA (15 μM). **(B−D)** IFN-β, IL-6, and TNF-α concentrations in supernatants of BMDMs pretreated with 3-PEHPC (1 mM, 18 h) and stimulated for 24 h with DMXAA (**B**; 10 μg/ml; n = 4 per group), poly(I:C) (**C**; 100 μg/ml; n = 4 per group) or CpG ODN (**D**; 5 μM; n = 3−4 per group), measured by ELISA. **(E−G)** *Ifnb1*, *Il6*, and *Tnf* mRNA in BMDMs pretreated with GGOH (50 μM, 18 h) and stimulated for 8 h with DMXAA (**E**; 10 μg/ml; n = 6 per group), poly(I:C) (**F**; 100 μg/ml; n = 4−6 per group) or CpG ODN (**G**; 5 μM; n = 4 per group), measured by qPCR. Data are mean ± SEM. Data are representative of three [(A) to (G)] independent experiments. *p* values were determined with one-way ANOVA [(B) to (G)]. ns, not significant; \**p* < 0.05; \*\**p* < 0.01; \*\*\**p* < 0.001; \*\*\*\**p* < 0.0001.

Given that endosomal maturation and lysosomal degradation also terminate TLR3 and TLR9 activation, we asked whether responses to endosomal nucleic-acid receptors were also sensitive to this metabolic perturbation^6,7^. In BMDMs, 3-PEHPC increased IFN-β, TNF-α, and IL-6 secretion following challenge with the TLR3 agonist poly(I:C) or the TLR9 agonist CpG-ODN **(Figures 4C and 4D)**. Next, we examined whether supplementing GGPP could reduce agonist-induced response in the absence of MVAi. GGOH treatment attenuated *Ifnb1*, *Tnf*, and *Il6* transcription in response to poly(I:C), CpG-ODN, and DMXAA **(Figures 4E–4G)**. Together, these findings implicate GGPP-dependent Rab prenylation in STING attenuation and show that responses to endosomal TLR agonists are also sensitive to GGPP availability.

### Modulating GGPP availability enhances protective immunity or suppresses persistent inflammatory responses

GGPP availability influences STING signal duration and the magnitude of responses to endosomal TLR agonists. This metabolic link suggests a dual therapeutic strategy: restricting GGPP to bolster IFN-I-driven antiviral and antitumor responses, or elevating GGPP to curb chronic interferon production in autoimmune disease.

We first tested whether MVAi improves viral control during HSV-1 infection. In cGAMP-stimulated THP-1 cells, simvastatin or zoledronate treatment reduced viral glycoprotein D accumulation at 24 h post-infection **(Figure 5A)**. In C57BL/6 mice, initiating drug treatment 2 h post-challenge elevated serum IFN-β, suppressed viral gene expression in the spleen and liver, and significantly improved host survival **(Figures 5B, S2A and S2B)**. Thus, post-exposure MVAi enhances protective antiviral immunity *in vivo*.

**Figure 5.**
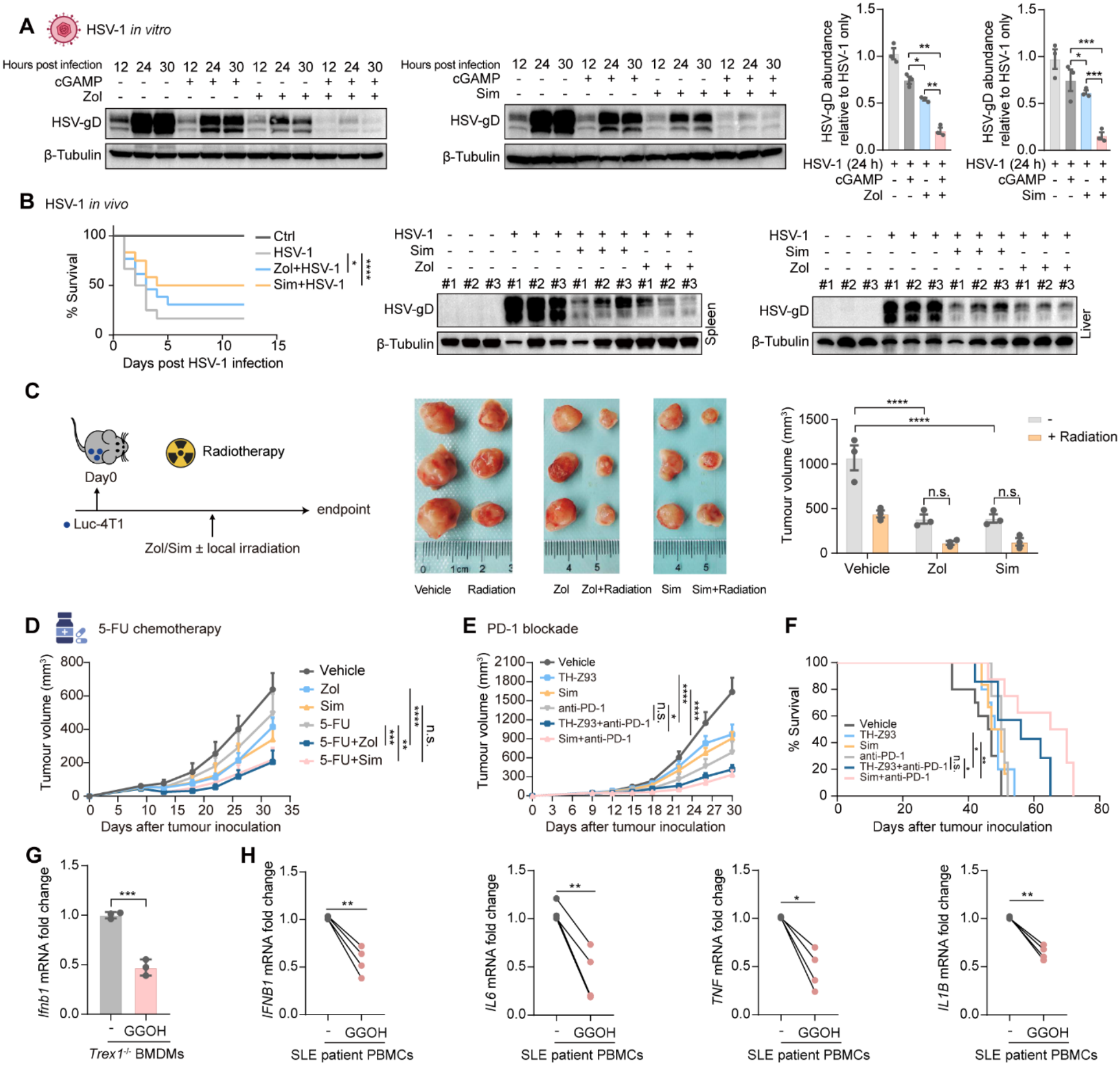
Manipulating GGPP availability strengthens protective immunity or restrains persistent interferon responses. **(A)** HSV glycoprotein D (HSV-gD) abundance in HSV-1-GFP-infected THP-1 cells (MOI = 1) treated with cGAMP (0.5 μM), Zol (5 μM), Sim (2 μM), or the indicated combinations. Representative immunoblots (left) and HSV-gD abundance at 24 h relative to virus-only controls (right) are shown (n = 3 per group). **(B)** Survival curves (left) of HSV-1-infected C57BL/6 mice (n = 12 per group) treated with Zol (2 mg/kg, starting 2 h after infection, daily for 2 days) or Sim (5 mg/kg, starting 2 h after infection, daily for 2 days), and HSV-gD expression in spleen and liver from representative mice (right, β-Tubulin as loading control; n = 3 mice per group). HSV-gD abundance in spleen and liver was examined 24 h after infection in a separate cohort treated using the same treatment. **(C)** Luc-4T1-bearing BALB/c mice were treated with local irradiation, Zol (1 mg/kg every 6 days), Sim (2 mg/kg every 2 days), or the indicated combinations. The treatment schedule (left), excised tumors (middle), and endpoint tumor volumes (right) are shown (n = 3 mice per group). **(D)** Tumor growth in Luc-4T1-bearing BALB/c mice treated with Zol, Sim, 5-FU alone (50 mg/kg) or in combination with Zol (1 mg/kg, every 6 days) or Sim (2 mg/kg, every 2 days) (n = 4–5 mice per group). **(E)** Tumor growth in MC38-bearing C57BL/6 mice treated with TH-Z93, Sim, anti-PD-1 antibody (200 μg/mouse, every 3 days) alone or in combination with TH-Z93 (1 mg/kg, every 6 days) or Sim (2 mg/kg, every 2 days) (n = 7 mice per group). **(F)** Kaplan-Meier survival curves of Luc-4T1-bearing BALB/c mice treated with anti-PD-1 antibody (200 μg/mouse, every 3 days) alone or in combination with TH-Z93 (1 mg/kg, every 6 days) or Sim (2 mg/kg, every 2 days) (n = 4−10 mice per group). **(G)** Ifnb1 mRNA in *Trex1*^⁻/⁻^ BMDMs treated with GGOH (10 μM, 48 h), measured by qPCR (n = 3 per group). **(H)** *IFNB1*, *IL6*, *TNF*, and *IL1B* mRNA in PBMCs from patients with systemic lupus erythematosus (SLE), cultured with or without GGOH (20 μM) for 48 h and analyzed by qPCR (n = 4 patients). Data are mean ± SEM. Data are representative of three [(A)] independent experiments. p values were determined with one-way ANOVA (A) or two-way analysis of variance (ANOVA) [(C) to (E)] or Log-Rank (Mantel-Cox) test [(B) and (F)] or unpaired Student’s t test (G) or paired t test (H). ns, not significant; *p < 0.05; **p < 0.01; ***p < 0.001; ****p < 0.0001.

We next tested MVAi in combination with cancer therapies linked to endogenous DNA sensing. Because radiotherapy and 5-fluorouracil (5-FU) trigger cGAS–STING-dependent antitumor immunity^25,26^, we reasoned that MVAi would augment their therapeutic efficacy. In mice bearing luciferase-expressing 4T1 tumors, co-administering simvastatin or zoledronate alongside local fractionated radiation (6 Gy × 2) suppressed tumor expansion, reduced endpoint tumor volume, and lowered bioluminescence relative to monotherapies **(Figures 5C and S2C)**. Both inhibitors similarly potentiated 5-FU responses **(Figure 5D)**. Given the CD8⁺ T-cell requirement identified in our tumor models, we also paired MVAi with checkpoint blockade to relieve adaptive immune suppression. Simvastatin or TH-Z93^27^, a lipophilic zoledronate analog, cooperated with anti-PD-1 therapy against MC38 tumors **(Figure 5E)**. Furthermore, in the 4T1 pulmonary metastasis model, combined MVAi and PD-1 blockade reduced lung tumor burden and extended overall survival **(Figures 5F and S2D)**. Thus, MVAi enhances the efficacy of both DNA-damaging cytotoxic regimens and immune checkpoint inhibitors.

Conversely, we examined whether increasing GGPP supply could suppress persistent interferon activity driven by endogenous DNA. The exonuclease TREX1 degrades cytosolic DNA; its deficiency leads to constitutive cGAS–STING activation^28^. In *Trex1*-deficient macrophages, GGOH supplementation suppressed baseline *Ifnb1* transcription in the absence of exogenous agonists **(Figure 5G)**, demonstrating that auto-inflammatory interferon signaling remains susceptible to metabolic tuning. We next evaluated patient-derived immune cells. In peripheral blood mononuclear cells from patients with systemic lupus erythematosus, GGOH suppressed *IFNB1* along with key inflammatory transcripts, including *IL6*, *TNF*, and *IL1B* **(Figure 5H)**. GGOH exerted comparable suppressive effects in cells from patients with systemic sclerosis **(Figure S2E)**. Together, these findings show that GGOH supplementation suppresses ongoing interferon and inflammatory transcription in Trex1-deficient macrophages and patient-derived immune cells.

## Discussion

Termination of an innate response requires more than withdrawal of the stimulus. Our findings show that the cellular capacity to attenuate activated STING depends in part on nonsterol mevalonate metabolism. Under GGPP restriction, STING reaches the Golgi but persists longer after activation, accompanied by sustained TBK1–IRF3 signaling. While GGTase-I-mediated modification of Rac1 was previously shown to restrain MAVS signalosome assembly^15^, our findings implicate a distinct biochemical use of GGPP in IFN-I regulation: GGTase-II-dependent Rab prenylation in the post-Golgi attenuation of activated STING, expanding the roles of GGPP in immune regulation. Because statins and bisphosphonates reduce GGPP availability by inhibiting different mevalonate-pathway enzymes, this mechanism identifies a shared host immune action that could contribute to the infection and cancer outcomes associated with these drug classes.

Cholesterol and GGPP influence STING through distinct biochemical pathways. Cholesterol homeostasis affects the physical membrane environment: restricting cholesterol synthesis can trigger STING-dependent IFN-I production, ER cholesterol restrains STING export, and the transport protein NPC1 delivers STING to lysosomes^12–14^. In contrast, GGPP serves as a lipid substrate for protein prenylation, enabling GGTase-II to attach Rab GTPases to membranes for vesicular transport. In our experiments, direct squalene synthase inhibition failed to copy the effects of MVAi. Conversely, genetic *Ggps1* deletion phenocopied MVAi, and GGOH replenishment restored STING localization to acidic lysosomes and normalized interferon output. Together, these experiments identify reduced GGPP availability as a major contributor to the enhanced interferon response during pathway inhibition; selective sterol-branch inhibition was insufficient to reproduce this effect.

Because Rab GTPases broadly coordinate endolysosomal trafficking, GGPP availability regulates innate pathways beyond STING. Vesicular transport dictates where nucleic acid sensors signal^29,30^, how activated receptors are cleared^6,7^, and how internalized antigens are processed for presentation^27,31^. Here, GGTase-II inhibition prolonged STING signaling and amplified responses to TLR3 and TLR9 agonists. Paired with our prior observation that impaired Rab prenylation delays antigen turnover to prolong cross-presentation^27^, these data connect GGPP availability to STING signal duration, responses to endosomal TLR agonists, and antigen persistence. These observations suggest that GGPP-dependent membrane traffic coordinates several aspects of immune function. Defining the relevant Rab proteins and examining TLR3 and TLR9 trafficking will establish how broadly this regulation operates through signal attenuation.

These findings provide a clear mechanistic rationale for repurposing statins and bisphosphonates in cancer immunotherapy. Because their efficacy requires host STING, IFN-I signaling, and CD8⁺ T cells, their clinical evaluation must consider host immune status alongside direct tumor cytotoxicity. The requirement for dendritic cells highlights the need to optimize drug exposure within antigen-presenting cells. Dosing strategies or formulations designed for cardiovascular or skeletal diseases may require modification to maximize target engagement in lymphoid tissues or the tumor microenvironment. Delivery vehicles that concentrate drugs in draining lymph nodes could amplify local antitumor immunity while minimizing systemic off-target effects. Timing is also critical: pairing MVAi with treatments that induce cGAS–STING signaling (radiotherapy, 5-FU) or relieve T-cell exhaustion (anti-PD-1) enhanced treatment responses, supporting combination approaches that couple prolonged STING signaling with cytotoxic or immunomodulatory agents. Establishing the contribution of STING attenuation to the antiviral and combination-treatment benefits, together with drug exposure in relevant immune cells, will guide the translation of these findings.

Elevating intracellular GGPP offers a potential therapeutic avenue for diseases driven by concurrent IFN-I and pro-inflammatory cytokine expression. GGPP-dependent prenylation restrains NF-κB activation and Pyrin inflammasome assembly^32,33^; our findings support a role for GGPP availability in the attenuation of activated STING. Together, these activities provide a rationale for investigating metabolic reinforcement of immune restraint. GGOH suppressed interferon and inflammatory transcripts in patient-derived cells; whether this response involves restored STING clearance remains to be determined. Realizing this anti-inflammatory approach clinically will require methods to increase GGPP availability in relevant tissues, such as cell-targeted GGOH prodrugs, direct GGPP delivery systems, or small-molecule activators of endogenous GGPP synthesis. The *ex vivo* patient responses provide a basis for evaluating this approach in disease models.

## ACKNOWLEDGMENTS

We thank Li Wu for providing *Mavs*^⁻/⁻^ mice, Wenwen Zeng for *Trif* ^⁻/⁻^ and *Ifnar1*^⁻/⁻^ mice, Mingzhao Zhu for CD11c-DTR transgenic mice and Zhengfan Jiang for *Sting*^⁻/⁻^ mice. We express our gratitude to Yun Xia and Qian Xu for their contributions to the STING studies. We thank Wanli Liu and Zhengfan Jiang for insightful discussions and critical feedback at various stages of this work. During preparation of this manuscript, the authors used AI tools to assist with language editing and figure layout. These tools were not used to generate or modify experimental data or scientific images. The authors reviewed and verified all AI-assisted text and take full responsibility for the manuscript. This work was supported by the National Key Research and Development Program of China (grant numbers 2021YFC2302604, 2023YFC2306202), the National Natural Science Foundation of China (grant numbers 32530039, 82350109, 32601206). Additional support was provided by the Tsinghua-Peking Center for Life Sciences, the Beijing Frontier Research Center for Biological Structure, and the Postdoctoral Fellowship Program of the China Postdoctoral Science Foundation (grant numbers 2025T180735, 2024M751731).

## AUTHOR CONTRIBUTIONS

Y.Z. conceived the study and designed the research. K.F. completed the STING/endosomal TLR signaling, human PBMC and nucleic-acid-sensing studies. K.F., Y.C., H.X., J.H., X. Zhou, N.C., X.L., and Y.Y. contributed to animal experiments. H.X., J.H., K.F., Y.C. and X. Zhou contributed to tumor immunity and STING-related in vivo studies. J.H., K.F., Y.C., N.C. and J.X. contributed to antiviral experiments. Q.Z. and X.C. synthesized related compounds and contributed to formulation development. K.F., X. Zhang and R.M. collected human samples and performed related cellular assays. C.Z. provided supervision and conceptual input. Y.Z., K.F., Y.C. and X.M. wrote the manuscript, with editing by Y.S. and E.O. All authors discussed the results and approved the manuscript.

## DATA AVAILABILITY

All data supporting the findings in this study are provided in the main text and supplementary materials.

---

**Supplementary Fig. S1.**
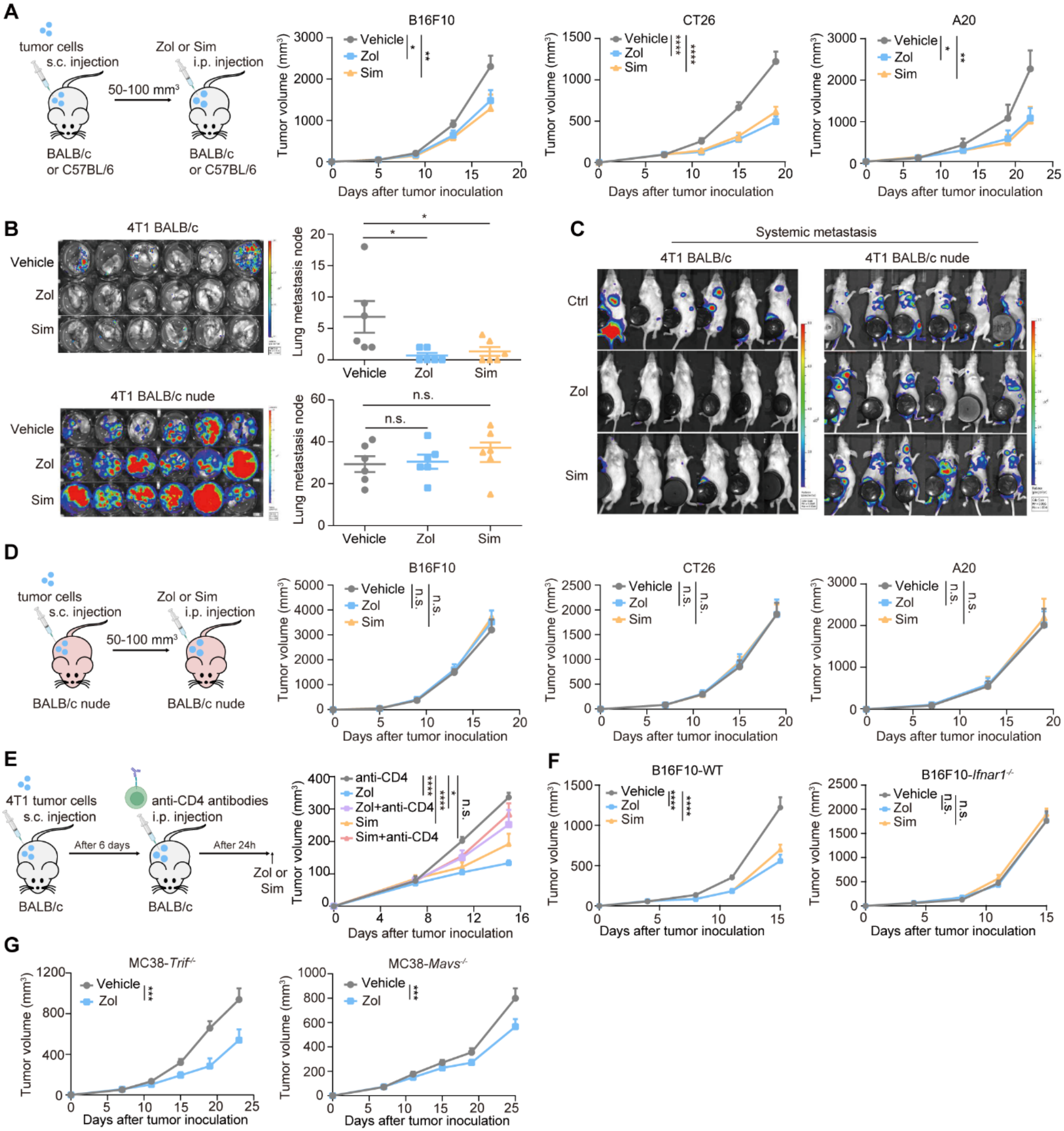
Mevalonate-pathway inhibition suppresses tumor growth and metastasis through T cell- and IFNAR-dependent immunity. **(A)** Experimental schema (left) and tumor growth curves (right) in C57BL/6 mice bearing B16F10 tumors (n = 9 mice per group) or BALB/c mice bearing CT26 (n = 7 mice per group) or A20 tumors (n = 7 mice per group) and treated with Zol (2 mg/kg, every 4 days) or Sim (2 mg/kg, every 2 days) after tumors reached 50–100 mm^3^. **(B)** Representative *ex vivo* lung bioluminescence images (left) and numbers of lung metastatic nodules (right) in BALB/c and BALB/c nude mice bearing luciferase-expressing 4T1 (Luc-4T1) tumors. Zol (1 mg/kg every 6 days) or Sim (2 mg/kg every 2 days) was administered intraperitoneally beginning 7 days after tumor inoculation (n = 6 mice per group). **(C)** Representative whole-body bioluminescence images of Luc-4T1-bearing BALB/c and BALB/c nude mice treated as in **(B)** (n = 6 mice per group). **(D)** Experimental schema (left) and tumor growth curves (right) in BALB/c nude mice bearing B16F10 (n = 8 mice per group), CT26 (n = 6 mice per group), or A20 tumors (n = 4−5 mice per group) treated with the same MVAi regimens as in **(A)**. **(E)** Experimental schema (left) and tumor growth curves (right) showing the effect of CD4⁺ T cell depletion on MVAi-mediated control of 4T1 tumors (n = 5 mice per group). CD4⁺ T cells were depleted with antibody (100 μg per mouse). **(F)** Tumor growth curves in WT and *Ifnar1*^⁻/⁻^ C57BL/6 mice bearing B16F10 tumors and treated with Zol (2 mg/kg, every 4 days) or Sim (2 mg/kg, every 2 days) after tumors reached 50–100 mm^3^ (WT, n = 10−11 mice per group; *Ifnar1*^⁻/⁻^, n = 8−9 mice per group). **(G)** Tumor growth curves in *Trif* ^⁻/⁻^and *Mavs*^⁻/⁻^ C57BL/6 mice bearing MC38 tumors and treated with Zol (2 mg/kg, every 4 days) after tumors reached 50–100 mm^3^ (*Trif* ^⁻/⁻^, n = 5 mice per group; *Mavs*^⁻/⁻^, n = 11−12 mice per group). Data are mean ± SEM. *p* values were determined with one-way ANOVA (B) or two-way analysis of variance (ANOVA) [(A) and (D) to (G)]. ns, not significant; \**p* < 0.05; \*\**p* < 0.01; \*\*\**p* < 0.001; \*\*\*\**p* < 0.0001.

**Supplementary Fig. S2.**
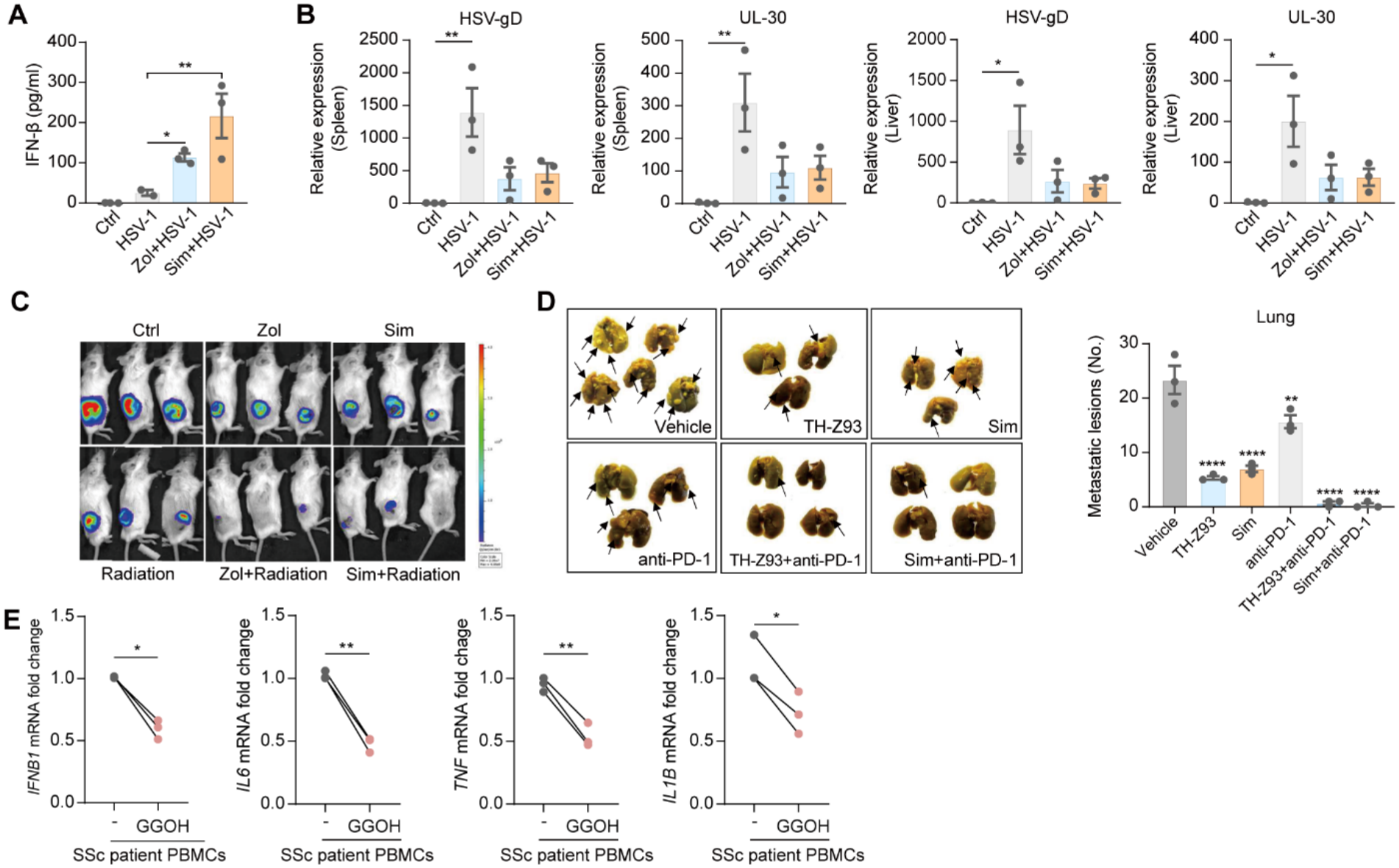
Targeting GGPP metabolism enhances antiviral and antitumor immunity while restraining patient inflammatory responses. **(A and B)** Serum IFN-β levels (**A**) and relative viral gene expression (HSV-gD and UL-30) in spleen and liver (**B**) from HSV-1-infected mice treated with Zol or Sim. IFN-β was measured by ELISA and viral gene expression was measured by qPCR (n = 3 mice per group). **(C)** Representative whole-body bioluminescence images from the experiment in Figure 5C. **(D)** Representative lungs (left) and numbers of metastatic lesions (right) on day 31 from the experiment in Figure 5F (n = 3 mice per group). **(E)** *IFNB1*, *IL6*, *TNF* and *IL1B* mRNA in systemic sclerosis (SSc) patient PBMCs treated with GGOH (20 μM) for 48 h, measured by qPCR (n = 3 patients). Data are mean ± SEM. *p* values were determined with one-way ANOVA [(A), (B) and (D)] or paired t test (E). ns, not significant; \**p* < 0.05; \*\**p* < 0.01; \*\*\**p* < 0.001; \*\*\*\**p* < 0.0001.

## MATERIALS AND METHODS

### Mice

C57BL/6, BALB/c, and BALB/c nude mice were obtained from Vital River (China). Genetically modified mice used in this study included *Sting*^⁻/⁻^, *Mavs*^⁻/⁻^, *Trif* ^⁻/⁻^, *Ifnar1*^⁻/⁻^ and CD11c-DTR mice, all on a C57BL/6 background, generously provided by external scientists. *LysM-cre Ggps1^flox/flox^* animals were generated by crossing *Ggps1^flox/flox^* mice (B6; 29-GGPS1^tm1MARC^, Model Animal Research Center of Nanjing University, China) with *LysM-cre* mice (B6.129P2-*Lyz2^tm1(cre)^ ^Ifo^*/J, Jackson Laboratory). Trex1 KO (C57BL/6JGpt-Trex1^em1Cd1194^/Gpt, strain T013987) mice were obtained from GemPharmatech. All experiments were conducted in facilities licensed by the Science and Technology Commission of Beijing Municipality (SYXK-2014-0024) and accredited by the Association for Assessment and Accreditation of Laboratory Animal Care International (AAALAC). Experimental protocols were approved by the Institutional Animal Care and Use Committee (IACUC) of Tsinghua University.

### Cell lines

A20, B16F10, DC2.4 and THP-1 cells were cultured in RPMI 1640 medium (Gibco) supplemented with 10% heat-inactivated fetal bovine serum (FBS, BioInd) and 1% penicillin/streptomycin (Beyotime). 293T, 4T1, CT26, MC38 and HeLa STING-110GFP cells were cultured in DMEM (Gibco) supplemented with 10% heat-inactivated FBS and 1% penicillin-streptomycin at 37 ℃ and 5% CO_2_. All cell lines were purchased from ATCC or generously provided by colleagues.

### Primary cells

Bone marrow-derived dendritic cells (BMDCs) were generated from C57BL/6 mice bone marrow cultured in RPMI 1640 supplemented with 10% heat-inactivated FBS, 1% penicillin/streptomycin, 20 ng/ml IL-4 (PeproTech), and 20 ng/ml GM-CSF (PeproTech) at 37 ℃, 5% CO_2_. Non-adherent cells were collected on day 7 and used immediately. BMDC purity (>90% CD11c^+^) was confirmed by flow cytometry (PE-anti-CD11c, BioLegend).

Bone marrow-derived macrophages (BMDMs) were generated as described previously^34^. C57BL/6 mice bone marrow cells were cultured for 5 days in DMEM supplemented with 20% L929 cell-conditioned medium, 10% heat-inactivated FBS, and 1% penicillin-streptomycin. Adherent cells were harvested on day 5, re-seeded in complete DMEM containing 10% heat-inactivated FBS, and 1% penicillin-streptomycin overnight before experiments.

## METHOD DETAILS

### Reagents

Simvastatin (Cat #38956), diphtheria toxin (Cat #D0564), 5-fluorouracil (5-FU, Cat #F6627), Triton X-100 (Cat #T8787) were from Sigma. CpG ODN1826 (Cat #tlrl-1826-1), DMXAA (Cat #tlrl-dmx), cGAMP (Cat #tlrl-nacga23-02), ISD (Cat #tlrl-isdn), poly(dA:dT) (Cat #tlrl-patc), LyoVec (Cat #lyec-1), poly(I:C) HMW (Cat #tlrl-pic) were from InvivoGen. Zoledronate (Cat #16172B) was from Adamas. 3-PEHPC (Cat #HY-16011) was from MedChemExpress. Geranylgeraniol (GGOH, Cat #1026898) was from Leyan. TH-Z93^27^ and BPH-652^35^ were prepared and characterized as reported. LysoTracker Deep Red (Cat #L12492) and ER-Tracker Blue-White DPX (Cat #E12353) were from Invitrogen. Ampicillin (Cat #A8180) was from Solarbio. Trp2(180-188) (Cat #AS-61058) was from AnaSpec. D-luciferin (Cat #LUCK-1G) was from Gold Biotechnology. Diphtheria toxin (DT, Cat #10R-D113d) was from Fitzgerald.

Antibodies: GM130 (BD Biosciences, Cat #610823); STING (Proteintech, Cat #19851-1-AP); p-STING (Cell Signaling Technology, Cat #19781); p-TBK1 (Cell Signaling Technology, Cat #5483); p-IRF3 (Cell Signaling Technology, Cat #4947); β-Tubulin (Tianjin Sungene Biotech, Cat #KM9003); HRP-labeled goat anti-mouse IgG (H+L) (Southern Biotech, Cat #1036-05); HSV-1 gD (Santa Cruz, Cat #sc-21719); APC anti-mouse CD4 (BioLegend, Cat #100412); PE anti-mouse CD11c (BioLegend, Cat #117308); Purified anti-mouse CD16/32 (BioLegend, Cat #101302); eBioscience fixable viability dye eFluor 506 (Invitrogen, Cat #65-0866-14); Purified anti-mouse CD8 (BioLegend, Cat #100767); Purified anti-mouse CD4 (BioLegend, Cat #100461); Anti-PD-1 (Bioxcell, Cat #BE0033).

### Human samples

Patients with newly diagnosed systemic lupus erythematosus (SLE) or systemic sclerosis (SSc) were enrolled. Eligibility criteria included: age 18–80 years; no prior exposure to systemic glucocorticoids or immunosuppressive/immunomodulatory agents before enrollment. SLE was classified according to the 2019 EULAR/ACR criteria (antinuclear antibody titer ≥1:80 and a cumulative score ≥10 for clinical and immunological domains)^36^. SSc was classified according to the 2013 ACR/EULAR criteria (total score ≥9)^37^. Common exclusion criteria were: coexistence of other autoimmune diseases, active infection, malignancy, pregnancy or lactation, severe organ dysfunction, or any condition that, in the investigator’s opinion, would compromise the study. Residual blood samples were obtained from patients during routine clinical care, and no additional samples were collected specifically for this study. The study was approved by the Tsinghua University Science and Technology Ethics Committee (Approval No. THU-01-2026-0066). The requirement for written informed consent was waived by the Ethics Committee, and oral consent was obtained in accordance with the approved protocol. All samples were de-identified before analysis and handled in accordance with institutional guidelines and the Declaration of Helsinki. Peripheral blood mononuclear cells (PBMCs) were isolated from blood samples by density gradient centrifugation. The isolated PBMCs were seeded at a density of 1 × 10^6^ cells/ml in 24-well plates and cultured in the presence of 20 μM GGOH for 48 h.

### RNA extraction and quantitative PCR

Cells were lysed with TRIzol (Yeasen), and total RNA was extracted according to the manufacturer’s instructions. cDNA was synthesized through reverse transcription. qPCR was performed on a CFX-384 (Bio-Rad) using SYBR Green master mix (Yeasen). Expression was normalized to *Gapdh/GAPDH* and calculated by the 2^−ΔΔCt^ method. Primer sequences are listed in Table S1.

### Cytokine detection

BMDMs or BMDCs (5 × 10^5^ cells/ml; 96-well plates) were treated as indicated, and cell supernatants were collected for cytokine analysis.

IL-6 and TNF-α (Invitrogen) were quantified by ELISA according to manufacturers’ protocols. IFN-β was measured using the IFN-β bioluminescent ELISA kit (InvivoGen).

### Western blotting

Supernatant proteins were precipitated with methanol/chloroform. Lysate proteins were isolated using strong RIPA lysis buffer (Beyotime). Collected proteins were electrophoresed on an 8–12% SDS-polyacrylamide gel and transferred to a polyvinylidene difluoride (PVDF) membrane (Millipore). Membranes were blocked with 5% skimmed milk in PBS containing 0.1% Tween 20 (PBST) for 1 h at room temperature, followed by incubation with primary antibodies at 4℃ overnight. The reactivity was determined using HRP-conjugated secondary antibodies (Beyotime) and developed with BeyoECL Plus (Beyotime). Protein bands were detected using a Tanon-5200 Chemiluminescent Imaging System (Tanon).

### shRNA-mediated silencing of SREBP2

SREBF2-targeting shRNA plasmids (TRCN0000217166 and TRCN0000215753) were obtained from the Tsinghua University shRNA library. Control and packaging plasmids (pSPAX2 and pMD2.G) were amplified in DH5α and purified using standard methods. For lentiviral production, HEK293T cells (∼80% confluence in 10-cm dishes) were transfected in Opti-MEM with pSPAX2, pMD2.G, and shRNA plasmids at a ratio of 4:2:1 using polyethyleneimine (PEI; 3:1 PEI: DNA). Viral supernatants were collected 48 h post-transfection and filtered through 0.45 μm membranes. Target cells were infected with viral supernatant in the presence of polybrene (1 μg/ml). After 24 h, medium was replaced with fresh complete medium. Cells were cultured for 48–72 h and selected with 3 μg/ml puromycin for 10–14 days to establish stable knockdown lines. Knockdown efficiency was confirmed by RT-qPCR.

### Immunofluorescence microscopy

HeLa cells stably expressing hSTING-110-GFP were seeded in confocal dishes (Cellvis, D35-20-1-N) at 3×10^6^ cells/ml, pretreated with zoledronate (5 μM) or simvastatin (2 μM) for 12 h, then stimulated with cGAMP (2 μM) for 2 h or as indicated. For live cell imaging, cells were stained with LysoTracker Deep Red (Invitrogen, L12492) and ER-Tracker Blue-White DPX (Invitrogen, E12353) for 30 min (37 ℃).

For immunofluorescence staining, BMDMs, BMDCs, or HeLa hSTING-110-GFP cells were cultured on glass-bottom dishes (Cellvis) or coverslips (Biosharp, BS-14-RC), treated as described above, and then fixed with 4% paraformaldehyde (15 min, room temperature), permeabilized with 0.1% Triton X-100 in PBS (5 min), and blocked with 10% goat serum (1 h). Primary antibodies were applied in 3% BSA containing 0.25% Tween-20 overnight at 4 ℃, followed by Alexa Fluor–conjugated secondary antibodies (Thermo Fisher Scientific) for 2 h at room temperature. Nuclei were counterstained with DAPI.

Images were acquired using Zeiss LSM710 or LSM980 Airyscan2 confocal microscopes equipped with a 63× objective (NA 1.45). Image processing and quantitative analysis were performed using ZEN software (Zeiss) and ImageJ.

### *In vitro* antiviral assays

Herpes simplex virus type 1 GFP (HSV-1-GFP, KOS strain) was propagated in Vero cells, and viral supernatants were collected upon observation of cytopathic effect. For *in vitro* infection, THP-1 cells were infected with HSV-1 at a multiplicity of infection (MOI) of 1 and subsequently treated with cGAMP (0.5 μM) in combination with simvastatin (2 μM) or zoledronate (5 μM) for the indicated times. Viral glycoprotein D (gD) levels were analyzed by immunoblotting.

### Animal models

#### Therapeutic HSV-1 infection model

Age- and sex-matched C57BL/6 mice were infected with HSV-1 at 1×10^7^ PFU per mouse via intravenous injection (i.v.). After 2 h, mice were treated with PBS, zoledronate (2 mg/kg), or simvastatin (5 mg/kg) by intraperitoneal injection (i.p.) once daily for 2 days. Mouse livers and spleens were harvested and weighed at 24 h post-infection for further analysis. Immunoblotting and qPCR were used to measure viral biomolecule levels.

#### Subcutaneous tumor models (B16F10, 4T1, CT26, MC38, and A20)

Female mice (6 weeks) were injected subcutaneously (s.c.) into the right dorsal flank with B16F10 (C57BL/6; 2 × 10^5^ cells per mouse), A20 (BALB/c; 5 × 10^5^ cells per mouse) or 4T1 (BALB/c; 1 × 10^6^ cells per mouse), MC38 (C57BL/6; 1 × 10^6^ cells per mouse) and CT26 cells (BALB/c; 1 × 10^6^ cells per mouse). Treatment was initiated when tumors reached 50–100 mm^3^. All drugs were administered intraperitoneally: vehicle control (10% DMSO) every 2 days; zoledronate (2 mg/kg in PBS) every 4 days; and simvastatin (2 mg/kg in 10% DMSO) every 2 days. Tumor dimensions were measured every 3–4 days with calipers, and tumor volume was calculated as length × width^2^ / 2.

### Luciferase-expressing 4T1 (Luc-4T1) orthotopic mouse model

Six-week-old female BALB/c and BALB/c nude mice were injected into the mammary fat pad with 5 × 10^5^ Luc-4T1 cells per mouse. Seven days later, vehicle control received PBS or 10% DMSO; zoledronate was intraperitoneally injected (i.p.) at 1 mg/kg every 6 days for four doses; simvastatin was intraperitoneally injected (i.p.) at 2 mg/kg every 2 days for thirteen doses. On day 28 (BALB/c) and 21 (BALB/c nude), mice received D-luciferin (15 mg/ml; 200 μl i.p.) 10 min before imaging (Caliper IVIS Lumina II). In-situ tumors were covered during imaging. Mice were then euthanized and lungs excised for *ex vivo* bioluminescence.

### Dendritic cell depletion in CD11c-DTR mice

Female CD11c-DTR mice (6–8 weeks old) received intraperitoneal injections (i.p.) of diphtheria toxin (DT, 2 μg/kg) or PBS once weekly for 2 weeks to induce dendritic cell depletion. The frequency of CD11c⁺ cells in the spleen was assessed by flow cytometry to confirm depletion efficiency. Mice were then inoculated subcutaneously (s.c.) in the right dorsal flank with MC38 cells (1 × 10^6^ cells per mouse). Beginning on day 6 after tumor implantation, mice received weekly intraperitoneal injections of DT (2 μg/kg), followed 24 h later by zoledronate (1 mg/kg). Tumor size was measured every 3–4 days using calipers, and tumor volume was calculated as (length × width^2^) / 2.

### CD4^+^ T and CD8^+^ T cell depletion

Female BALB/c mice (6 weeks) were inoculated subcutaneously (s.c.) in the right dorsal flank with 4T1 cells (1 × 10^6^ cells per mouse). For T cell depletion, mice received intraperitoneal injections (i.p.) of anti-CD4 or anti-CD8 antibodies (100 μg per mouse) on day 6, 10 and 14. 24 h after antibody injection, zoledronate (1 mg/kg) or simvastatin (2 mg/kg) was administered intraperitoneally.

### Dendritic cell adoptive transfer in B16F10 tumor model

Female C57BL/6 mice were injected subcutaneously (s.c.) with B16F10 cells (2 × 10^5^). BMDCs (WT or *Sting^⁻/⁻^*) were treated with zoledronate (3 μM) or simvastatin (1 μM) for 24 h and pulsed with Trp2 (50 μg/ml, overnight). Mature BMDCs (1 × 10^6^ cells/mouse) were injected via hind paws on days 3 and 7. Tumor volume was calculated as above.

### Tumor models for MVAi in combination with radiation or chemotherapy

Female BALB/c mice (6 weeks) were inoculated subcutaneously (s.c.) in the left hip with Luc-4T1 cells (1 × 10^6^ cells per mouse). Treatment was initiated 7 days after tumor implantation.

For radiotherapy experiments, mice were randomized into six groups: vehicle, zoledronate, simvastatin, radiation alone, zoledronate plus radiation, and simvastatin plus radiation. Zoledronate (1 mg/kg) was administered intraperitoneally (i.p.) once every 6 days for a total of four doses, and simvastatin (2 mg/kg) was administered intraperitoneally (i.p.) once every 2 days for a total of 12 doses. Radiotherapy was delivered using an RS 2000 Pro X-ray irradiator at 6 Gy per mouse on days 7 and 19 post-inoculation, with irradiation confined to the tumor site. In combination groups, each agent was administered according to its respective monotherapy schedule. On day 31, mice received an intraperitoneal injection (i.p.) of D-luciferin (200 μl, 15 mg/ml), and bioluminescence imaging was performed 10 min later using an IVIS Lumina II system. Tumors were subsequently excised for photographic documentation.

For chemotherapy experiments, mice were assigned to six groups: vehicle, zoledronate, simvastatin, 5-fluorouracil (5-FU), zoledronate plus 5-FU, and simvastatin plus 5-FU. Zoledronate (1 mg/kg) was administered intraperitoneally (i.p.) once every 6 days for a total of three doses, and simvastatin (2 mg/kg) was administered intraperitoneally (i.p.) once every 2 days for a total of seven doses. 5-FU (50 mg/kg) was given intraperitoneally (i.p.) as a single dose on day 9. In combination groups, 5-FU was administered 1 day before zoledronate or simvastatin. Tumor growth was monitored throughout the experiment and recorded accordingly.

### Tumor models for MVAi in combination with anti-PD-1 antibody

Six-week-old female C57BL/6 mice (MC38 model) and BALB/c mice (orthotopic 4T1 models) were used.

For subcutaneous models, 1×10^6^ MC38 cells were inoculated subcutaneously (s.c.) into the left flank. Treatment was initiated on day 9 (MC38) after tumor implantation. Anti-PD-1 antibody was intraperitoneally injected (i.p.) at 200 μg per mouse every 3 days for five doses. TH-Z93 (1 mg/kg) was administered once every 6 days for four doses, and simvastatin (2 mg/kg) was administered once every 2 days for 11 doses. In anti-PD-1 antibody combination groups, each agent was administered according to its respective monotherapy schedule. Tumor volume was measured every 3–4 days using calipers and calculated as (length × width^2^)/2. Mice were euthanized when tumor volume reached 1,600 mm^3^.

For the orthotopic breast cancer model, 6-week-old SPF female BALB/c mice were injected into the mammary fat pad with 5 × 10^5^ Luc-4T1 cells per mouse. TH-Z93 (1 mg/kg) was intraperitoneally injected (i.p.) once every 6 days for three doses, simvastatin (2 mg/kg) was intraperitoneally injected (i.p.) once every 2 days for 11 doses, and anti-PD-1 antibody (200 μg per mouse) was intraperitoneally injected (i.p.) once every 3 days for seven doses. Combination groups received agents according to their respective schedules. Lungs were excised to enumerate metastatic nodules. Survival was monitored throughout the study.

### Quantification and statistical analysis

All results are expressed as the mean ± SEM. Statistical significance was determined by unpaired t-tests or paired t-test for two groups. For tests of statistical significance involving comparison of three or more groups, *p* values were calculated by one-way ANOVA tests. Two-way ANOVA was used to evaluate differences between treatment groups over time for *in vivo* tumor growth or two factors altering the interaction effect on the experimental results. For the survival studies, a Log-Rank (Mantel-Cox) test was used. *p* values of 0.05 or less were considered statistically significant and denoted as follows: \**p* < 0.05, \*\**p* < 0.01, \*\*\**p* < 0.001, \*\*\*\**p* < 0.0001. Statistical analysis was performed using GraphPad Prism.

---

**Table S1.**
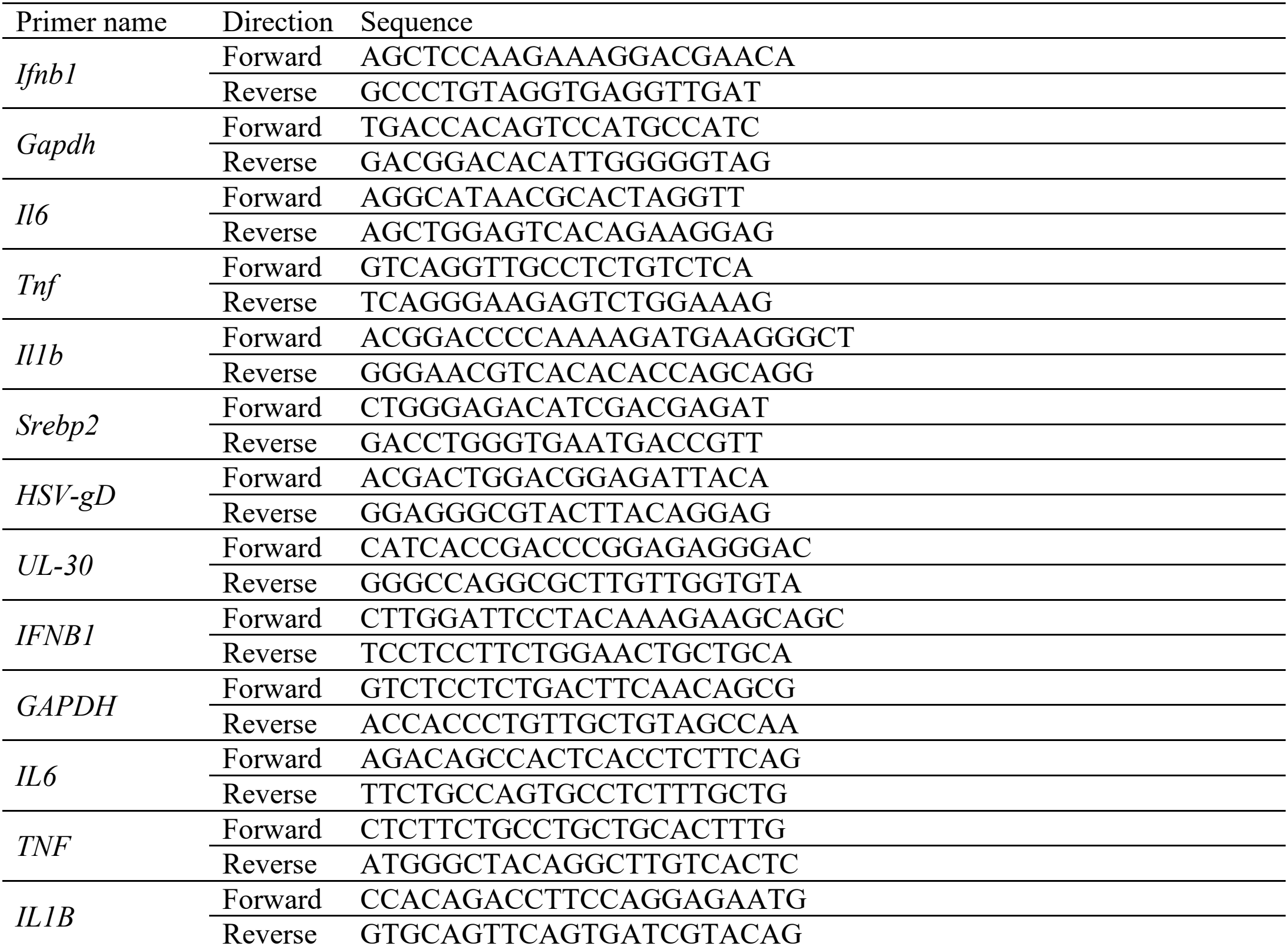
qPCR primers.

